# Workflow Design Limits LLM Agent Performance in Cancer Single-Cell RNA Sequencing Annotation

**DOI:** 10.64898/2026.12.14.773953

**Authors:** Vincent Chu, Maria Secrier, Shi Pan

## Abstract

Large language models (LLMs) show promise for automated single-cell RNA sequencing annotation, but their performance in cancer datasets and dependence on upstream computational workflows remain poorly characterised. We benchmarked five LLM agents across 73 datasets spanning 14 tumour types, evaluating end-to-end agents that perform their own clustering (BioMaster, Biomni) alongside cluster-conditioned agents that require pre-computed partitions (CASSIA, CellTypeAgent, mLLMCelltype). Under autonomous or standardised naïve-clustering conditions, mean annotation accuracy ranged from 0.275 (BioMaster) to 0.514 (Biomni). Inspecting how the end-to-end agents approached clustering revealed that both performed clustering in a single pass, with no inspection or parameter-adjustment step, in contrast to the iterative inspect-and-refine loop that expert bioinformaticians use. To assess the contribution of clustering quality, we repeated the evaluation using ground-truth-derived cell partitions. This improved performance substantially, with positive paired gain in 61 of 73 datasets. Biomni improved from 0.514 to 0.652, while CellTypeAgent showed the largest absolute gain, from 0.288 to 0.555. These findings demonstrate that upstream clustering quality substantially constrains the performance of LLM-based annotation systems. Improving agent workflows to support iterative clustering assessment and refinement may therefore be as important as improving the underlying language models for reliable automated cancer cell annotation.

## Introduction

Single-cell RNA sequencing has transformed our understanding of cellular heterogeneity in health and disease. Yet the field faces a growing paradox: while sequencing capacity scales rapidly, annotation throughput, the rate at which we can reliably assign biological identities to cells, remains fundamentally constrained by expert availability. Standard annotation workflows require researchers to iteratively cluster cells, identify marker genes, cross-reference biological literature, and refine groupings until biologically coherent populations emerge. In the context of cancer, this process is slow and inconsistent across laboratories [1–3].

Large language models (LLMs) have achieved strong performance on biomedical knowledge benchmarks, suggesting they encode substantial biological expertise [4]. Cell type annotation is a natural application of these models: it requires knowing which genes define which cell populations, which is exactly the kind of declarative knowledge LLMs represent well. Indeed, LLMs have demonstrated considerable agreement with expert cell type annotations when provided with marker gene sets [5], although their performance can vary across models, marker gene selection methods and annotation strategies [6–8]. Pairing this biological knowledge with tool-use capabilities through agentic frameworks creates systems that can call bioinformatics software, inspect outputs, and refine decisions programmatically, potentially reducing the need for expert intervention in the annotation process [9, 10]. Recent developments have ranged from annotation-specific frameworks incorporating multi-agent validation and external biological knowledge [11–13] to general-purpose agents capable of autonomous single-cell data analysis [14–16], with benchmarking efforts highlighting the importance of both agent architecture and the underlying LLM in determining performance [17].

Automated cell type annotation is particularly challenging in cancer, where malignant transformation and transcriptional heterogeneity can obscure cell identities [18]. While several computational approaches have been developed for cell type annotation across diverse tumour contexts [19, 20], systematic comparisons of LLM-based annotation agents in cancer remain limited. Furthermore, although previous studies have highlighted the sensitivity of LLM-based annotation to marker gene selection and clustering resolution [6, 7, 21], the extent to which annotation accuracy is constrained by the quality of the cell partitions from which these markers are derived remains less well understood across diverse tumour contexts and agentic workflows.

Here, we benchmarked five LLM annotation agents, two end-to-end systems that perform their own clustering (BioMaster [15], Biomni [16]) and three cluster-conditioned systems that require pre-computed partitions (CASSIA [11], CellTypeAgent [12], mLLMCelltype [13]), across 73 cancer scRNA-seq datasets spanning 14 tumour types. Inspecting how the end-to-end agents approached clustering during this benchmarking showed that neither performed the iterative inspect-and-refine loop that expert bioinformaticians use [22], and the cluster-conditioned tools, although framed as automated annotation pipelines, require pre-computed clusters as input and so implicitly assume that this upstream step has already been performed correctly [11–13]. To assess the extent to which upstream clustering constrains annotation accuracy, we provided all agents with ground truth cluster assignments from the original study annotations, replacing the partitions used in the initial benchmarking. Our findings highlight the importance of workflow design in both the development and benchmarking of LLM-based annotation systems.

## Results

### LLM agent cell annotation performance under autonomous and naive-cluster conditions

We evaluated five agents: BioMaster, Biomni, CASSIA, CellTypeAgent and mLLMCelltype (**Table 1**) across 73 scRNA-seq datasets drawn from the Curated Cancer Cell Atlas (3CA) [23], spanning 14 tumour types: brain (n=8), breast (7), colorectal (2), head and neck (3), hematologic (9), kidney (4), liver (2), lung (7), neuroendocrine (4), ovarian (10), pancreas (5), prostate (4), sarcoma (1), and skin (7). Ground-truth cell type labels were taken from the original study annotations as harmonised in 3CA (**Supplementary Tables 1-2**). We tested whether each agent could assign every cell in a dataset to the correct cell type category, scored against the ground-truth annotation, under two clustering conditions described below. To compare agents that use heterogeneous label vocabularies, all predicted and ground-truth labels were harmonised to a shared eight-label taxonomy (lymphoid, myeloid, endothelial, fibroblasts, epithelial non-malignant, malignant, benign, other non-neoplastic) using CelltypeEval prior to computing any metrics. All accuracy and F1 values reported below reflect this harmonised label set. Harmonisation was highly repeatable, and its prompt-sensitive boundary cases did not materially affect the reported results: reassigning all of them changed mean accuracy by at most 0.0012 overall and 0.006 for any agent (see Methods - Harmonisation reliability, **Supplementary Table 2b**).

**Table 1.** Agent architectural overview.

| **Agent** | **Architecture** | **Backbone** | **Clustering** | **Reference data** |
|---|---|---|---|---|
| **BioMaster** | Plan-Execute (rigid JSON task graph) | o3-mini-2025-01-31 | Autonomous: agent runs its own clustering | None; markers generated from LLM priors |
| **Biomni** | Plan-Execute + pre-built DataLake; iterative think-execute-observe | claude-sonnet-4-5 | Autonomous: agent runs its own clustering | 150 tools, 59 curated databases |
| **CASSIA** | Multi-agent pipeline (Annotator→Validator→Scorer→Reporter) | gpt-5.1 | Requires user-supplied clusters and markers; not autonomous | CellMarker, Cell Ontology |
| **CellTypeAgent** | Two-stage: LLM candidates + database verification | gpt-5.1 | Requires user-supplied clusters and markers; not autonomous | CZ CELLxGENE Discover |
| **mLLMCelltype** | Multi-LLM consensus (3 models + deliberation rounds) | gpt-5.1<br>gemini-3.1-pro-preview<br>qwen3.5-plus-02-15 | Requires user-supplied clusters and markers; not autonomous | LLM priors only (no external DB) |

In first instance, we ran all five agents under the most realistic inputs available given their architectures. BioMaster and Biomni, as end-to-end systems, received only the raw count matrix and a standardised annotation prompt, performing all preprocessing, clustering, and annotation autonomously. CASSIA, CellTypeAgent, and mLLMCelltype cannot perform clustering and require pre-computed clusters as input; for these agents we supplied a standardised naive Leiden clustering [24] applied uniformly across all 73 datasets without visual inspection.

Across the 73 datasets, performance varied substantially by agent and condition (**Table 2**). Among the end-to-end agents, Biomni achieved the highest mean accuracy under autonomous conditions (accuracy 0.514, macro F1 0.401). BioMaster performed substantially lower (accuracy 0.275, macro F1 0.176), with high variance across datasets: some datasets achieved accuracy above 0.75, while others resulted in execution failures in which the execution agent was unable to carry out the plan generated by the planning agent within the permitted number of retries (n=17 of 73 datasets affected, hence n=56 for BioMaster). Among the cluster-conditioned agents supplied with naive Leiden clusters, mLLMCelltype consensus achieved the highest accuracy (0.474, macro F1 0.414), followed closely by CASSIA (0.464, macro F1 0.407). CellTypeAgent returned lower accuracy in this setting (0.288, macro F1 0.132), comparable to BioMaster under autonomous conditions.

**Table 2.**
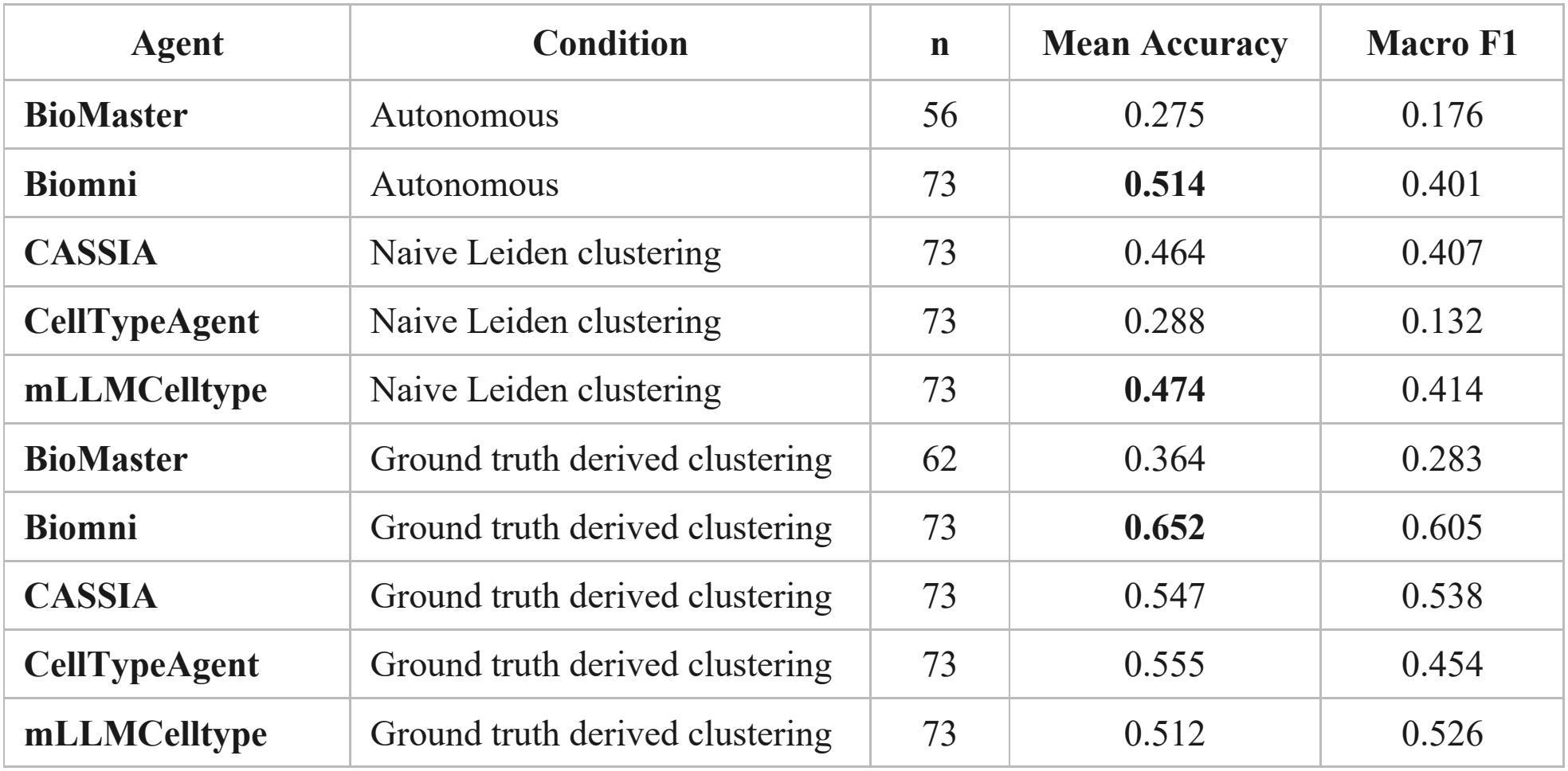
Performance under autonomous/naive-cluster and ground-truth-derived cluster conditions across all agents. Bold values indicate best accuracy in each condition block. For CASSIA, CellTypeAgent and mLLMCelltype the naive Leiden clusters were supplied by the evaluators rather than generated by the agent; BioMaster and Biomni cluster autonomously.

| **Agent** | **Condition** | **n** | **Mean Accuracy** | **Macro F1** |
|---|---|---|---|---|
| **BioMaster** | Autonomous | 56 | 0.275 | 0.176 |
| **Biomni** | Autonomous | 73 | **0.514** | 0.401 |
| **CASSIA** | Naive Leiden clustering | 73 | 0.464 | 0.407 |
| **CellTypeAgent** | Naive Leiden clustering | 73 | 0.288 | 0.132 |
| **mLLMCelltype** | Naive Leiden clustering | 73 | **0.474** | 0.414 |
| **BioMaster** | Ground truth derived clustering | 62 | 0.364 | 0.283 |
| **Biomni** | Ground truth derived clustering | 73 | **0.652** | 0.605 |
| **CASSIA** | Ground truth derived clustering | 73 | 0.547 | 0.538 |
| **CellTypeAgent** | Ground truth derived clustering | 73 | 0.555 | 0.454 |
| **mLLMCelltype** | Ground truth derived clustering | 73 | 0.512 | 0.526 |

These baseline rankings should be read with appropriate caution. A cluster bootstrap resampling the 73 datasets (Methods, Statistical analysis) reproduced the full five-agent rank order in only 44.6% of resamples under the naive/autonomous condition (57.9% under ground-truth-derived accuracy, 36.4% for the oracle-minus-naive gain). Robustness varied sharply by pair: Biomni’s rank as the top-performing agent was highly stable (93.7% of resamples under naïve clustering accuracy, 99.5% under ground-truth-derived accuracy), but the apparent edge of mLLMCelltype (0.474) over CASSIA (0.464) under naive/autonomous conditions was not: it reversed in 21.8% of resamples. The same pair was stable in the opposite direction under the other two metrics: CASSIA outranked mLLMCelltype in 96.1% of resamples under ground-truth-derived accuracy and 98.5% under the oracle-minus-naive gain.

The relatively lower performance of CellTypeAgent under naive clustering conditions is consistent with its verification architecture. Unlike CASSIA and mLLMCelltype, which use structured validation pipelines or consensus mechanisms to cross-check label assignments [11, 13], CellTypeAgent’s verification step relies on retrieving quantitative expression data from CZ CELLxGENE [25] for each candidate label [12]. When input clusters are noisy or mixed-lineage, the marker genes derived from those clusters may not correspond cleanly to any reference cell type in the database, limiting the ability of the verification step to resolve ambiguous predictions. This suggests CellTypeAgent’s performance may be more sensitive to upstream cluster quality than the other cluster-conditioned agents evaluated here.

### End-to-end agents cluster once, without inspection or refinement

In our initial benchmarking experiment all LLM agents demonstrated relatively modest performance. The agents differ in architecture, tooling and backbone model all at once, so low accuracy is consistent with several explanations: gaps in the models’ applied biological knowledge, limitations of the agent design, a poor fit between a given backbone’s behaviour and the harness built around it, or the quality of upstream inputs such as clustering. Because architecture and backbone are confounded across these systems (see Methods), this baseline comparison cannot separate those explanations or say how much each contributes. However, inspecting the outputs revealed a consistent limitation across all five agents: clustering was treated as a single-pass operation. We examined the execution plans and intermediate outputs produced by BioMaster and Biomni; the full plan generated by BioMaster for one representative run is given in **Supplementary Table 5**. Both agents treated clustering as a single discrete step. The agent selected a clustering algorithm, set parameters, typically defaults or heuristically chosen values, ran it once, and proceeded directly to marker extraction and annotation. There was no plan step for inspecting the resulting partition, no assessment of whether the UMAP structure was biologically coherent, and no mechanism for adjusting parameters and re-clustering based on what the initial partition revealed. The naive clustering supplied to the cluster-conditioned agents was, by construction, similarly single-pass.

Inspecting the scripts generated by BioMaster and the execution logs of Biomni also showed that both agents default to similar clustering hyperparameters, typically Leiden resolution values in the range 0.5–1.0 applied to a standard PCA representation with a moderate number of components. This is close to the naive standardised clustering we supplied to CASSIA, CellTypeAgent, and mLLMCelltype (resolution 0.8, 30 PCs). The autonomous clustering performed by BioMaster and Biomni is therefore qualitatively similar to the naive single-pass clustering applied to the cluster-conditioned agents: both are single-pass operations with default-like parameters and no inspection or refinement, so all five agents, in their baseline condition, were working from partitions of similar quality.

To assess whether this reflected a prompt design limitation rather than an architectural one, we explicitly instructed both agents to approach clustering iteratively, using language specifying inspection, assessment, and re-running until populations were well separated. Despite this, neither agent produced iterative clustering behaviour. The reasons are not straightforward to determine from the runs alone, but one plausible contributing factor is that the tool environments available to both agents do not return partition quality information to the language model after each clustering step (see Methods). Without a feedback signal such as a rendered UMAP, a silhouette score, or any quantitative summary of partition structure, the model has no basis on which to make a refinement decision even when instructed to do so. Second, BioMaster’s plan-execute architecture is step-based [15]: the planning agent decomposes the task into a fixed sequence of discrete steps upfront, and open-ended iteration, in which the number of cycles is not known in advance, is difficult to represent in this format. Even when iteration is specified in the prompt, the executing agent may resolve it as a single clustering step, since that is what the plan graph accommodates. We note this as a likely architectural constraint rather than a proven causal account; disentangling prompt sensitivity, tool availability, backbone model, and plan-execute dynamics in these systems would require controlled ablations beyond the scope of this study.

This is qualitatively different from how bioinformaticians approach clustering: an initial partition is examined visually, resolution or other parameters are adjusted, annotation is attempted, and the process is repeated, typically several times [2, 26]. The purpose is to ensure clusters correspond to real biological entities rather than technical artefacts or arbitrary divisions of continuous transcriptional space. Single-pass clustering frequently produces mixed-lineage partitions, particularly in complex tumour microenvironments, and these noisy partitions propagate errors into the annotation step regardless of how sophisticated the annotation logic is [26, 27]. The absence of this loop in both agents is therefore not a knowledge gap, since the agents are not missing biological understanding of how clustering should work, but a tooling and architecture gap. If single-pass clustering is a genuine bottleneck rather than a benign design choice, closing the gap artificially, by supplying ground-truth partitions, should raise performance for every agent. The second stage of the evaluation tests this.

### Providing ground truth clusters substantially improves performance across all agents

We re-ran all five agents with cluster assignments taken directly from the original 3CA study annotations: expert-curated partitions of the kind produced by standard expert annotation, which typically involves iterative clustering, marker inspection and manual refinement [2, 28]. Supplying these as input to all agents simultaneously decouples annotation performance from clustering quality, allowing us to assess each agent’s annotation logic with clustering error removed. Because these partitions are derived from the same annotations used as ground-truth labels, this condition is a ceiling rather than an achievable baseline (see Methods - Experimental conditions).

Replacing each agent’s input clusters with these ground truth partitions produced accuracy gains across all five agents (**Table 2**, **Figure 1**). Biomni’s mean accuracy rose from 0.514 to 0.652 (+0.138 absolute). CellTypeAgent showed the largest absolute gain of any agent, rising from 0.288 to 0.555 (+0.266): with clean input partitions, the marker signals derived from clusters were sufficiently coherent for its database verification step to resolve cell type assignments more reliably. CASSIA rose from 0.464 to 0.547 (+0.083). mLLMCelltype showed the smallest gain, from 0.474 to 0.512 (+0.038), consistent with its multi-model consensus mechanism already partially compensating for cluster noise in the naive condition. BioMaster rose from 0.275 to 0.364 (+0.093), computed across the 49 datasets BioMaster completed under both conditions, since its two condition means are drawn from partly different dataset sets (56 and 62 respectively; see Limitations). Every per-agent gain was significant on a two-sided Wilcoxon signed-rank test over the datasets that agent completed in both conditions (p = 0.021 for BioMaster and p < 0.001 for the other four agents, **Figure 1**). **Supplementary Figure 1** shows the effect for one representative dataset (liver, from Sun et al [29]): under the naive/autonomous condition BioMaster’s predictions collapse almost entirely to a single label (lymphoid), whereas supplying ground-truth clusters recovers much of the structure visible in the ground truth; the other four agents show smaller but visible degradations under the naive condition.

**Figure 1.**
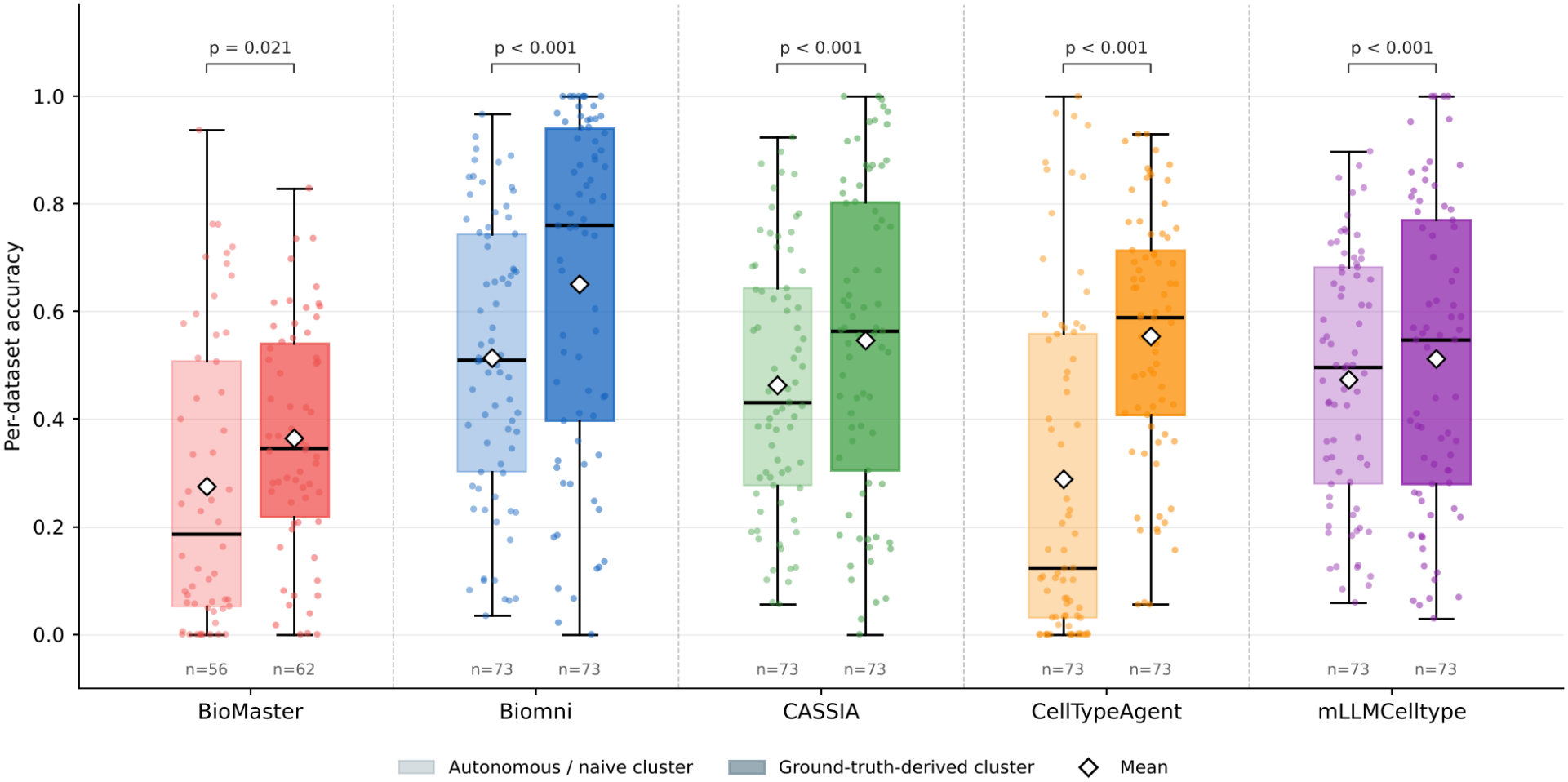
Per-dataset annotation accuracy for each agent under autonomous or naive-cluster and ground-truth-derived cluster conditions. Each point is one dataset; boxes show the interquartile range, whiskers extend to 1.5×IQR and diamonds mark means. n is the number of datasets completed in that condition (73 in both conditions for Biomni, CASSIA, CellTypeAgent and mLLMCelltype; 56 autonomous and 62 ground-truth-derived for BioMaster). p-values are from two-sided Wilcoxon signed-rank tests on the paired per-dataset differences over the datasets completed in both conditions (49 for BioMaster). For BioMaster and Biomni the baseline is fully autonomous performance; for CASSIA, CellTypeAgent and mLLMCelltype the baseline uses a standardised naive Leiden clustering supplied by the evaluators.

This naive-to-ground-truth-derived gap is not only evidence that clustering constrains performance; for the three cluster-conditioned agents, it is also a direct measure of a potential hidden evaluation bias. CASSIA, CellTypeAgent, and mLLMCelltype are conventionally benchmarked with expert-curated clusters supplied as input, which implicitly credits the annotation system with the most labour-intensive step of the pipeline. The gains reported above (+0.266 for CellTypeAgent, +0.083 for CASSIA, +0.038 for mLLMCelltype, and the analogous +0.138 and +0.093 for Biomni and BioMaster) therefore represent the portion of each system’s benchmark accuracy attributable to cluster quality rather than annotation reasoning, not just evidence that clustering matters. We return to the implications of this for how the field benchmarks these tools in the Discussion.

### Influence of marker gene variability on BioMaster performance

A second architectural feature of BioMaster can be examined directly because it generates Python and R scripts at runtime, so its intermediate outputs can be inspected. BioMaster generates marker gene lists from LLM priors during planning, before the data have been clustered or inspected, rather than retrieving them from a fixed reference database or deriving them from the observed clusters. Because LLM sampling is stochastic, the same cell type category can receive different marker genes in different runs. To quantify this, we compiled a marker frequency plot for each cell type category across the 111 runs, pooled over both clustering conditions, that specified explicit marker sets (**Supplementary Figure 2**). The markers chosen were biologically appropriate and, for well-defined lineages, highly consistent: *CD3D* and *CD3E* appeared in all 110 runs that specified lymphoid markers, *PECAM1* and *VWF* in all 111 endothelial specifications, *COL1A1* in 110 of 111 fibroblast specifications and *EPCAM* in 109 of 111 epithelial non-malignant specifications. Variability was concentrated in categories whose markers depend on tissue or tumour type. For malignant cells, *MKI67*, a marker of proliferation, was the only gene used in more than half of runs (66 of 111); for benign cells no gene appeared in more than 11 of 109 runs; and for other non-neoplastic the most frequent gene, *RGS5*, appeared in 38 of 96. The same pattern held within each condition separately (63 naive/autonomous and 48 ground-truth-derived runs), and gene usage did not differ significantly between conditions for any of the 53 genes used in at least 10 runs (Fisher’s exact test, Bonferroni-corrected); the largest nominal difference was *MKI67* for malignant (48% of naive vs 75% of ground-truth-derived runs).

This variability does not appear to affect performance. Across the 47 of BioMaster’s 56 naive-condition runs with an extractable marker set, a per-run consistency score (Jaccard similarity against the modal marker set used across runs, weighted by per-category cell counts) was not significantly correlated with that run’s accuracy (Pearson r = 0.258, p = 0.079; Spearman r = 0.203, p = 0.171; partial r = 0.124, p = 0.406 after controlling for tissue; see Methods). This is consistent with the markers used being, in most runs, the canonical ones a bioinformatician would choose. Marker variability is therefore a reproducibility consideration rather than a significant source of error in our tested scenarios.

### Per-tissue cell annotation performance

To examine how performance varied across cancer contexts, we computed mean accuracy per tissue type under both the naive/autonomous and ground-truth-derived cluster conditions, averaged across all agents (**Supplementary Tables 3-4**, **Figure 2**). Under the naive/autonomous condition, performance was strongest in lung (0.546), head and neck (0.489), skin (0.490), and liver (0.484) cancers, and the lowest in colorectal (0.239), brain (0.296), and hematologic (0.319) cancers. Under ground-truth-derived cluster conditions, lung (0.703), ovarian (0.649), head and neck (0.643), and skin (0.639) cancers remained among the strongest performers. Brain (0.329) and hematologic (0.382) remained the lowest, indicating that annotation difficulty in these tissues is not primarily resolved by clustering quality alone.

**Figure 2.**
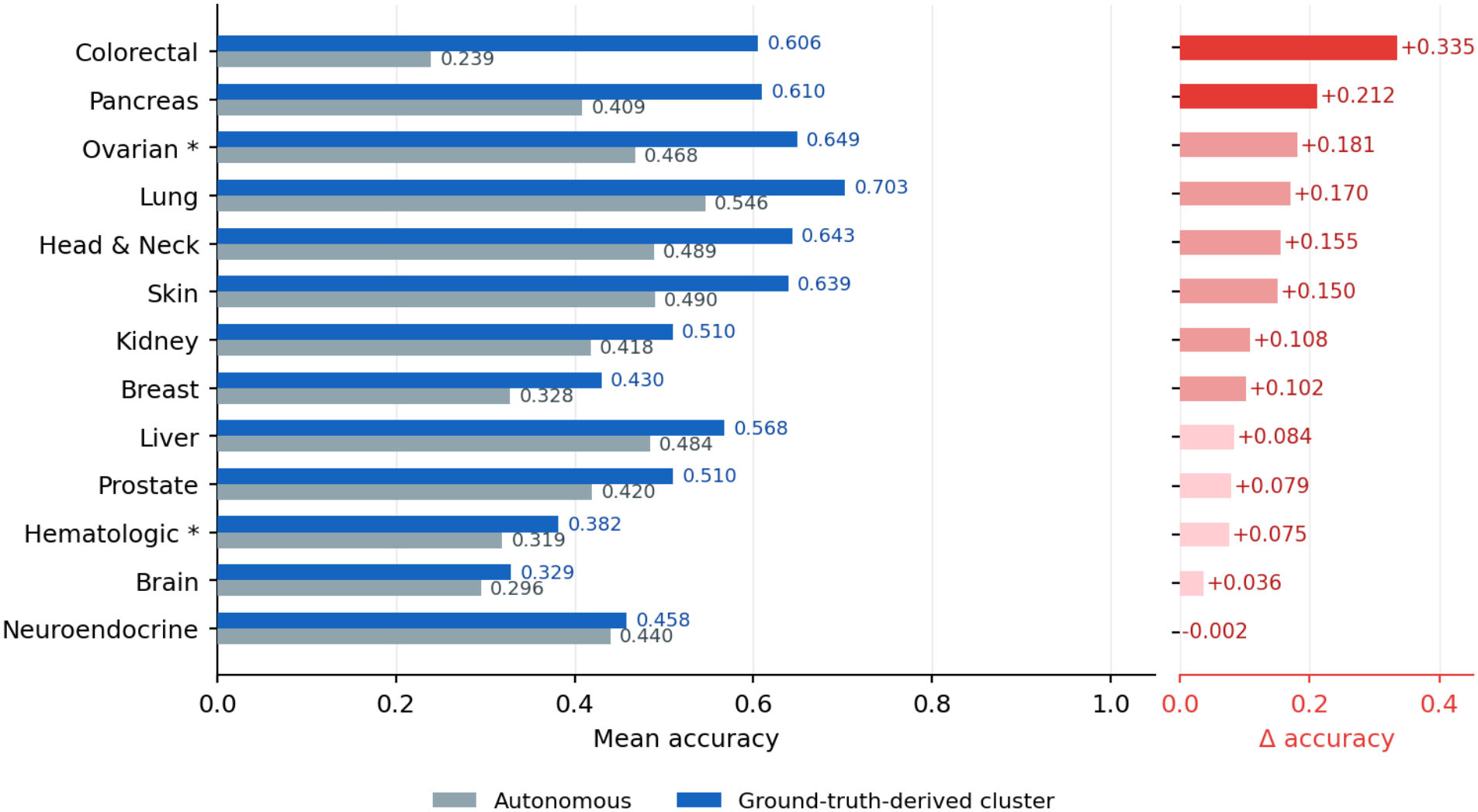
Per-tissue accuracy across all agents under naïve/autonomous and ground-truth-derived cluster conditions. Left panel: mean accuracy per tissue under naïve/autonomous (grey) and ground-truth-derived cluster (blue) conditions, sorted by paired difference in accuracy (Δ). Right panel: mean paired Δ over datasets completed in both conditions. Asterisks mark tissues in which the paired gain remained significant after Holm correction (Wilcoxon signed-rank test). Sarcoma (n=1) is excluded.

The magnitude of improvement from naive to ground-truth-derived clustering varied across tissues (**Supplementary Table 4**). Pooled across all 73 datasets the paired gain was unambiguous: mean +0.125, positive in 61 of 73 datasets (Wilcoxon signed-rank p < 10⁻⁹). Of the six tissues with enough datasets for a formal test (see Methods - Statistical analysis), four showed a significant gain (ovarian +0.18, positive in 9 of 10 datasets; hematologic +0.08, 8 of 9; lung +0.17, 7 of 7; skin +0.15, 6 of 7), of which ovarian and hematologic remained significant after Holm correction for multiple comparisons; brain (+0.04) and breast (+0.10) did not reach significance (**Figure 2**, **Supplementary Table 4**). Gains in the remaining tissues are reported descriptively: pancreas was positive in all five datasets (+0.21), whereas neuroendocrine showed no gain (−0.00; 2 of 4 positive). Thus, despite modest tissue-to-tissue variation in performance, an overall gain was observed across the board when using ground-truth clustering as input.

### Per-agent per-tissue breakdown

In **Figures 3-4** and **Supplementary Table 3**, we extend the tissue analysis to show how each individual agent performs across tissues under both conditions. Biomni recorded the highest mean accuracy in 8 of the 13 tissues with more than one dataset under ground-truth-derived cluster conditions; CellTypeAgent led on colorectal, liver, prostate and skin cancers, and CASSIA on pancreatic cancer. Pancreatic cancer is a partial exception, but a weak one: CASSIA’s mean exceeded Biomni’s (0.742 vs 0.643), yet CASSIA was higher on only two of the five pancreas datasets, with Biomni higher on the other three. The difference in means was carried by two large wins, and with only five datasets we did not test it formally. CellTypeAgent led on skin cancer (0.714), a comparison better supported by the larger number of skin cancer datasets (n=7). Its apparent lead on colorectal (0.767) rested on only two datasets and should be read descriptively; we do not treat it as evidence that its CZ CELLxGENE verification step is specifically effective for colorectal cell types.

**Figure 3.**
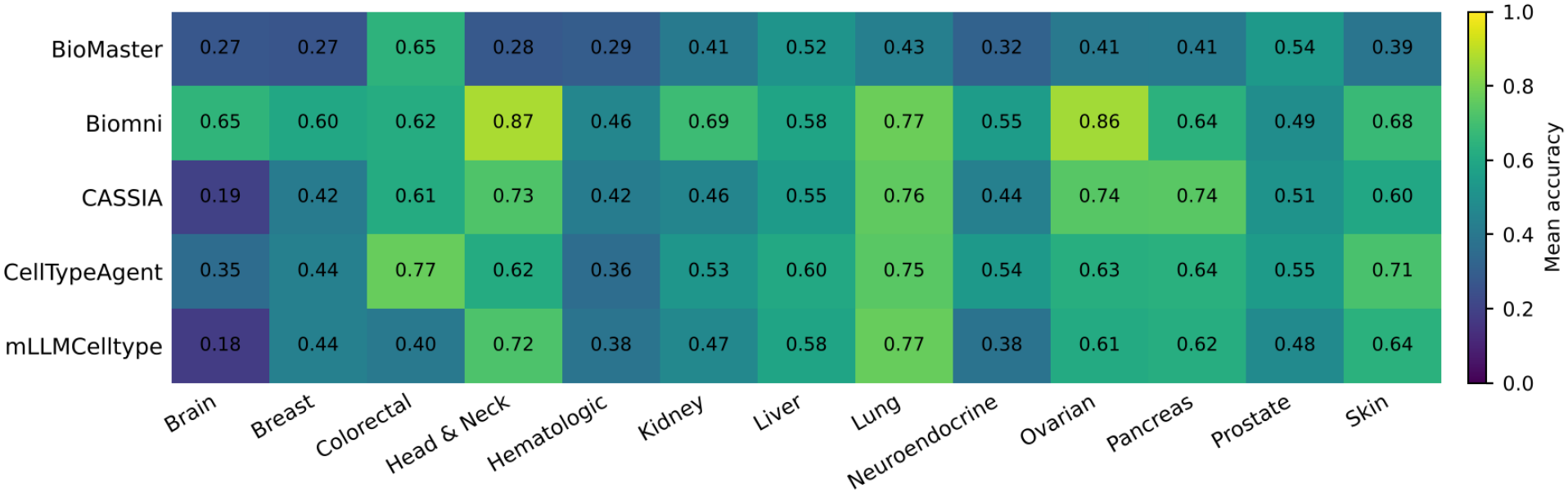
Ground-truth-derived cluster accuracy for each agent and tumour type. Sarcoma was excluded. Colour runs from low (dark purple) to high (yellow) accuracy.

**Figure 4.**
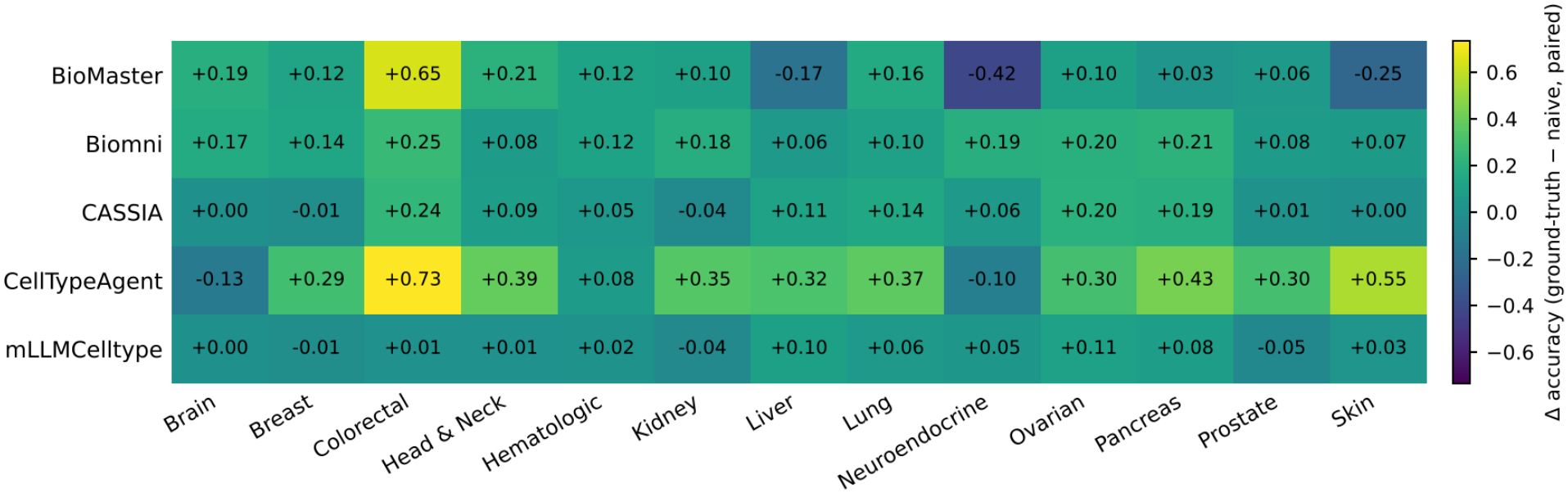
Δ accuracy (ground-truth-derived minus naive) for each agent and tumour type. Each cell is the mean per-dataset difference over the datasets that agent completed in both conditions, so BioMaster’s values are paired rather than differences of two means. Colour runs from negative (dark purple) to positive (yellow).

Comparing the naive and ground-truth-derived columns within each agent (**Supplementary Table 3**, **Figure 4**) shows that the gains from ground-truth-derived clustering are not evenly distributed across agents and tissues. The largest single gain was CellTypeAgent on colorectal cancer (+0.73), and BioMaster showed a decline in performance in liver cancer (0.69 to 0.52). Both rest on only two datasets, so we report them as observations rather than as evidence for a tissue-specific mechanism. Patterns at this granularity are exploratory and would need more datasets per tissue to establish.

## Discussion

This study benchmarked five LLM-based annotation agents across 73 cancer scRNA-seq datasets and found that none reliably replicates the expert annotation workflow across all cancer types tested, although in some tissues performance under ground-truth-derived clusters was relatively high (for example, Biomni reached a mean accuracy of 0.87 on head and neck and 0.86 on ovarian tumours). Performance may reflect two interacting factors: the biological complexity of cancer transcriptomes, which poses challenges for annotation reasoning regardless of pipeline design, and a workflow design gap that is more tractable. End-to-end agents treated clustering as a single-pass operation with no inspection or refinement, while cluster-conditioned agents delegated clustering entirely to the user. Neither approach reproduces the iterative, inspect-and-refine process that expert bioinformaticians employ during annotation. When we supplied all agents with ground-truth-derived cluster partitions from the original study authors, accuracy improved substantially across all five agents, indicating that clustering quality is a significant bottleneck.

Default clustering parameters are not inherently wrong, but applying them without inspection can be problematic: the iterative validation that experts perform exists precisely because no single parameterisation is reliably appropriate across datasets [26, 27]. The same finding bears on how the cluster-conditioned tools should be framed. CASSIA, CellTypeAgent, and mLLMCelltype are designed to operate on pre-computed clusters and marker gene sets [11–13], and our results suggest they can achieve higher annotation accuracy when given high-quality partitions; but that dependency needs to be stated plainly, because annotation accuracy in these tools is upstream-constrained, and benchmarks that evaluate them on pre-computed clusters are not measuring end-to-end performance.

However, clustering is not the only constraint. Accuracy under ground-truth-derived cluster conditions still varies widely, both between individual datasets (**Figure 1**) and across tumour types (**Figure 3**, **Supplementary Table 4**). Brain and hematologic tumours remain the two lowest-accuracy tissues in both conditions, which suggests that factors other than clustering limit performance there. One such factor is cellular composition. The other twelve tumour types are solid tumours whose samples consist largely of malignant cells, non-malignant epithelium, stroma, vasculature and infiltrating immune cells, the populations the eight-label taxonomy distinguishes. Brain tumour samples are instead dominated by neural and glial lineages (astrocytes, oligodendrocytes, oligodendrocyte precursor cells, neurons), which the taxonomy groups together as other non-neoplastic and which malignant glioma states closely resemble [30]. Hematologic samples are dominated by haematopoietic stem and progenitor, erythroid and megakaryocytic lineages, which have no dedicated category, and by leukaemic blasts that are transcriptionally close to normal progenitors [31]. Part of the performance reduction in these two tissues may therefore reflect how far their cell composition departs from that of the solid tumours around which the taxonomy was defined, rather than annotation reasoning alone; this study does not separate the two. These findings suggest that improving clustering alone may not be sufficient for reliable annotation. For instance, complementary evidence such as copy number alterations can be used in cancer studies to distinguish malignant from non-malignant cells [32].

Taken together, these results suggest that current LLM agents occupy a middle ground: capable of reasonable annotation in transcriptionally separable contexts when given adequate partitions, but not yet reliable enough for autonomous deployment across the full range of cancer types and microenvironments represented in datasets like 3CA.

A broader implication of these findings concerns how cluster-conditioned annotation tools are evaluated in the literature. Recent benchmarks of systems such as CASSIA, CellTypeAgent, and mLLMCelltype report encouraging performance figures [11–13], but these are typically measured under conditions where expert-curated or study-specific clusters are supplied as input. This implicitly inherits the most labour-intensive and expert-dependent step of the entire pipeline [2, 3]. We term this potential source of bias expert-defined clustering inflation: the measured accuracy of cluster-conditioned annotators reflects not only the quality of the annotation reasoning but also the quality of the provided clusters, potentially overestimating performance in an end-to-end automated setting.

Our naive-to-ground-truth-derived gap illustrates the potential magnitude of this effect. Benchmarks that supply expert-defined clusters without explicitly acknowledging this dependency may overestimate end-to-end annotation performance. As the field moves toward fully automated pipelines, closing the gap between ground-truth-derived cluster and naive-cluster performance will be important.

Two architectural patterns stand out from the results as candidates for improvement. The first is the single-pass clustering behaviour shared by all agents tested. Prompting alone did not close this gap: explicitly instructing both end-to-end agents to cluster iteratively did not change their behaviour, which may reflect a tooling constraint. Without a mechanism to return partition quality information (a rendered UMAP, graph modularity or neighbourhood purity, or any quantitative summary of cluster structure) to the language model after each clustering step, the agent may have insufficient evidence to make a refinement decision. Ensuring that annotation is performed iteratively therefore has to be built into the agent’s tools and plan structure, not only requested in the prompt. This is not a knowledge gap; the agents are not missing biological understanding of how clustering should work. It is a feedback loop gap, and it is addressable through tool design rather than model improvement. This limitation is shared by BioMaster and Biomni despite the two agents running on different backbone models (o3-mini and Claude Sonnet 4.5, respectively), suggesting that it is not restricted to a single LLM. An agent architecture that exposes clustering quality metrics as inspectable outputs after each iteration would, in principle, enable the kind of parameter adjustment and re-evaluation that expert practice depends on.

The second pattern concerns how agents commit to marker gene specifications. BioMaster generates marker lists from LLM priors during the planning phase, before the data has been clustered or inspected. This upfront commitment means that marker specifications are determined independently of the actual transcriptional structure of the dataset, and because LLM sampling is stochastic, the same cell type receives different specifications across runs. mLLMCelltype, by contrast, does not use an external reference database either, yet under ground-truth-derived clusters achieves performance comparable to CASSIA and CellTypeAgent, both of which do. This raises the possibility that the variability may be less about the absence of reference data per se and more about the architectural decision to commit to markers before seeing cluster evidence. Approaches that derive marker specifications from the observed differential expression of each cluster, rather than generating them upfront from priors, may be better positioned to produce consistent, data-grounded annotations regardless of whether an external database is available.

Taken together, neither of these patterns requires a better language model to address. Both are properties of how current agent architectures are designed around the annotation task, and both suggest that a promising direction is an agent that treats clustering as an iterative, inspection-driven process and derives annotation decisions from cluster evidence rather than pre-committed priors, with iteration enforced by the agent’s tools and plan structure rather than left to the prompt. Flagging uncertain annotations for expert review may also improve the practical utility of these workflows.

### Limitations

Several limitations of this study should be noted. The naive clustering baseline used a single Leiden parameter set (resolution 0.8, 30 principal components) applied uniformly across all 73 datasets without visual inspection or tissue-specific tuning. This is intentional, since it reflects the kind of single-pass clustering that an automated pipeline would produce, but it means the naive condition represents one specific clustering configuration rather than a comprehensive sample of possible naive approaches. The ground-truth-derived cluster condition represents a true upper bound: the partitions supplied are the curated cell assignments from the original study authors, produced through expert annotation, which in standard practice involves iterative clustering, marker inspection and manual refinement [2, 26, 28], and which no agent in this study reproduced. Performance under this condition should therefore be interpreted as a ceiling on what annotation logic can achieve given ideal inputs, not as a practically attainable baseline. The 73 datasets are also a curated collection of studies (3CA) rather than a random sample from a defined population, with heterogeneous composition across tissues and not equally powered, so the statistical tests reported here describe variability across datasets of this kind, not across cancer scRNA-seq data in general.

The label-harmonisation judge is highly repeatable, and its prompt-driven boundary disagreements have a negligible effect on the aggregate results (see Methods - Harmonisation reliability). The 41 boundary labels on which the two prompts disagree have been compiled for review by a domain expert. The eight-label taxonomy itself was defined around the cell populations of solid tumours. Brain and hematologic datasets are composed largely of lineages it does not separately represent: neural and glial cells were grouped as other non-neoplastic, and haematopoietic stem and progenitor, erythroid and megakaryocytic cells were assigned by the judge to either myeloid or other non-neoplastic depending on label wording. Per-tissue accuracies for these two tissues should be interpreted with this in mind, and further highlight the importance of pre-existing knowledge on cancer tissue-specific cell types and markers.

This study did not evaluate any point between the naive and ground-truth-derived extremes. The naive condition uses one fixed, uninspected Leiden parameterisation; the oracle condition uses the ground-truth partition itself. The performance of a realistic automated pipeline, one incorporating iterative refinement, parameter search, or partition-quality feedback, remains unmeasured. Implementing and evaluating such an automated iterative clustering step is accordingly a direct target for future work.

All agents were evaluated using minimal standardised prompts. Extended prompt engineering or system-specific tuning may improve individual agent performance, and the results reported here reflect each tool’s out-of-the-box behaviour rather than its optimised ceiling. Additionally, API-based agents are subject to changes in underlying model backends over time; performance figures reflect the model versions available at the time of evaluation and may not be fully reproducible as backends are updated. Finally, BioMaster completed only a subset of datasets in each condition due to execution failures: 56 of 73 under autonomous conditions and 62 of 73 under ground-truth-derived clusters, with only 49 datasets completing successfully under both. The two condition-level means are therefore computed over partly different datasets, and the reported gain for BioMaster is calculated on the 49 paired datasets only (see Methods); tissue-level comparisons involving BioMaster should be interpreted with this in mind. Notably, 7 datasets that completed under autonomous clustering failed when supplied with ground-truth-derived clusters, indicating that the substituted partitions themselves can disrupt BioMaster’s generated pipeline; we did not investigate the cause of these failures further.

At the time this study was conducted, during preliminary testing, we found that each end-to-end harness ran reliably only with a specific backbone: BioMaster with o3-series models and Biomni with Claude. Substituting other models produced output that the harness’s parsing and tool-calling logic could not consume, so each agent was evaluated with the backbone its harness required, and harness and backbone are treated as a single system throughout. Architecture and backbone are therefore confounded wherever they differ between systems, and cross-backbone comparisons are outside the scope of this study. This is a rapidly evolving area, and these observations may not hold for later versions of the tools. Furthermore, we did not compare these agents with conventional annotation methods, including cancer-specific approaches. Moreover, we cannot exclude prior exposure of the underlying LLMs to these publicly available datasets or their annotations during training.

## Conclusions

We benchmarked five LLM-based annotation agents across 73 cancer scRNA-seq datasets and found that clustering quality imposes an important constraint on annotation performance. Supplying ground-truth-derived partitions in place of naive or autonomous clustering raised accuracy substantially across all agents, demonstrating that current systems have the capacity to annotate cells more accurately than their default workflows allow. Future development and benchmarking of agentic annotation tools should take this into account.

## Methods

### Agents

Each agent was evaluated as a complete, released system (architecture, tooling, and backbone model together, using the configuration required or recommended by its original implementation) rather than as an architecture tested independently of its backbone. This matches how these tools are actually built and used, but it also means architecture and backbone model are confounded wherever they differ across systems (see Limitations).

We evaluated five agents representing distinct approaches to annotation automation (**Table 1**). BioMaster uses a plan-execute architecture with a rigid JSON task graph: a Planning Agent decomposes the goal into steps, a Task Agent generates and runs Python and R scripts, and a Debug Agent handles local errors without revising the plan (**Figure 5**, **Supplementary Table 5**). The plan is generated once, before any data are read, and executed in fixed order; a failed step is retried up to a fixed number of times, but steps are never added, reordered or revisited. Marker gene sets are generated from the LLM’s internal priors rather than retrieved from a fixed database. BioMaster was run with the o3-mini-2025-01-31 backbone.

**Figure 5.**
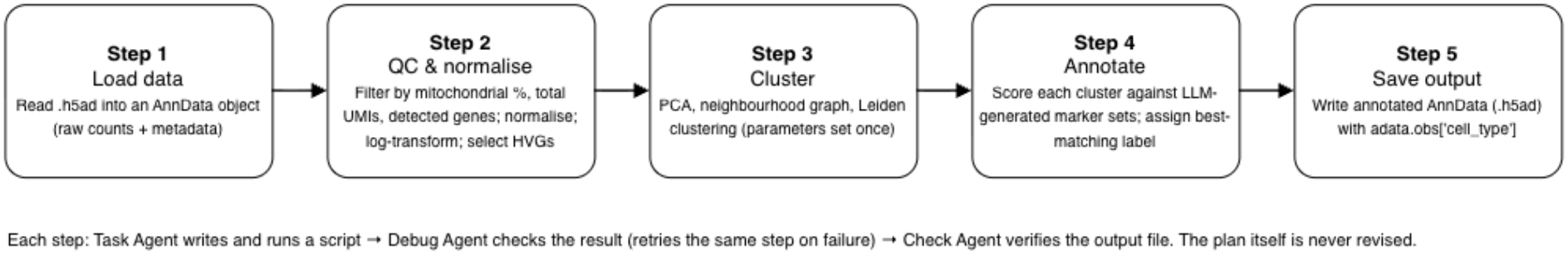
BioMaster’s plan-execute pipeline for one representative successful run (brain dataset, Choudhury et al [37]). The planner decomposes annotation into five fixed steps, each executed by the task agent in turn: data loading, quality control and normalisation, PCA and Leiden clustering, marker-based annotation, and output. The full step-by-step plan is given in Supplementary Table 5.

Biomni extends the plan-execute paradigm with a pre-built environment of approximately 150 tools, 105 software packages, and 59 curated databases. It uses the CodeAct framework [33], which supports iterative think-execute-observe cycles allowing the agent to revise its approach based on intermediate outputs. Observations returned to the model are text only; figures produced during execution are saved to the run log but are not shown to the model. Biomni was run with Claude Sonnet 4.5.

CASSIA, CellTypeAgent, and mLLMCelltype all require pre-computed clusters and marker gene lists as inputs; they do not perform clustering themselves. CASSIA (GPT-5.1) routes each cluster through a five-agent pipeline covering annotation, validation, formatting, scoring, and reporting, with retrieval from CellMarker [34] and the Cell Ontology [35]. CellTypeAgent (GPT-5.1) generates candidate labels and verifies them against quantitative expression data from CZ CELLxGENE. mLLMCelltype aggregates predictions from three LLMs (GPT-5.1, Gemini-3.1-Pro-Preview, and Qwen3.5-Plus) through a deliberation mechanism requiring 66.7% consensus before finalising a label. The three constituent models were selected based on their performance on the MedQA benchmark (USMLE-format biomedical questions) [36], which provides a proxy for biomedical domain knowledge. BioMaster and Biomni were run on the backbones their harnesses require, as other models did not run reliably in them (see Limitations). Statements about each harness’s control flow are based on inspection of the code versions used in this study.

### Data

We used 73 study-level scRNA-seq datasets from the Curated Cancer Cell Atlas [23], spanning 14 tumour types: brain (8 datasets), breast (7), colorectal (2), head and neck (3), hematologic (9), kidney (4), liver (2), lung (7), neuroendocrine (4), ovarian (10), pancreas (5), prostate (4), sarcoma (1), and skin (7). Ground-truth cell type labels were taken from the original study annotations as harmonised in 3CA.

### Experimental conditions

We compared two clustering conditions. In the autonomous/naïve condition, BioMaster and Biomni received only the raw count matrix and a standardised annotation prompt; all preprocessing, clustering, marker extraction, and annotation were performed by the agent autonomously. For the three cluster-conditioned agents, which cannot perform clustering, we supplied a naïve standardised Leiden clustering: library-size normalisation to 10,000 counts per cell followed by log1p transformation, highly variable gene selection (min_mean=0.0125, max_mean=3, min_disp=0.5), Leiden clustering on 30 principal components at resolution 0.8 with a KNN graph of 10 neighbours [38], applied uniformly across all datasets without visual inspection.

In the ground-truth-derived cluster condition, all five agents received cluster assignments taken directly from the ground truth annotations in the 3CA dataset: the expert-defined cell partitions produced by the original study authors using domain expertise and validated reference markers. Supplying these as input isolates the contribution of clustering quality to annotation performance. All other conditions were held constant between experiments. Because these partitions are constructed by grouping cells that already share the same (harmonised) ground-truth label, the ground-truth-derived condition does not evaluate an achievable clustering method; it evaluates annotation performance when clustering error is set to zero by construction.

### Prompts

BioMaster and Biomni were prompted using a standardised template specifying the task and a fixed set of expected cell type labels. Providing an explicit label set is consistent with the plan-execute capability of these agents, where the planning step benefits from well-defined output constraints. The prompt read: “Annotate all cells in the input AnnData (.h5ad) with exactly one label from: [Lymphoid, Myeloid, Endothelial, Fibroblasts, Epithelial_non_malignant, Malignant, Benign, Other_non_neoplastic]. Save the updated AnnData object to a .h5ad file.” The label set was selected to cover the major compartments present across the 3CA pan-cancer compendium. CASSIA, CellTypeAgent, and mLLMCelltype were run using their default prompting interfaces with cluster-level marker gene lists supplied as input; no custom prompt engineering was applied.

### Evaluation

#### CelltypeEval: label harmonisation and evaluation

##### Taxonomy design

All predicted and ground-truth labels were harmonised to a shared eight-label taxonomy prior to metric computation: lymphoid (B cells, T cells, NK cells, plasma cells), myeloid (monocytes, macrophages, dendritic cells, neutrophils, mast cells), endothelial (vascular and lymphatic endothelial cells), fibroblasts (stromal, mesenchymal, stellate, and myofibroblast-like cells), epithelial non-malignant (keratinocytes, hepatocytes, ductal, goblet, and enterocyte subtypes), malignant (tumour cells), benign (benign lesion-associated epithelial states), and other non-neoplastic (glia, neurons, erythrocytes, cycling cells, and low-quality cells not captured above).

##### Label harmonisation

Harmonisation proceeded in two stages. A persistent mapping store (label_mappings.json) was checked first; labels previously resolved were mapped immediately without a model call, ensuring deterministic and reproducible harmonisation across runs. Novel labels were passed to an LLM judge (llm_judge.py) prompted with the eight allowed taxonomy labels and instructed to return a single label. The judge is gpt-5.2 at temperature 0, and the resulting mapping is used to compute every result reported in this paper. The returned label was validated against the allowed set; failed validations triggered a second, more constrained attempt. Successfully resolved mappings were written back to the mapping store. The judge was constrained to return one of the eight taxonomy labels, so every label resolves to a category and none is left unmapped or dropped from metric computation. This avoids silently shrinking the denominator or advantaging agents that emit vague labels, but it means a label with no close match is assigned to the nearest available category rather than flagged: harmonisation error therefore takes the form of misassignment rather than omission. Across the study, 2,790 unique raw labels were resolved in this way (**Supplementary Table 2a**); their length ranged from 3 to 205 characters (median 27), with 118 labels exceeding 80 characters and three embedding marker gene lists, which is why a fixed lookup table is not sufficient for harmonisation here.

##### Harmonisation reliability

The label mapping used to compute every result in this paper was produced by gpt-5.2 at temperature 0 with a fixed prompt (see *Label harmonisation* above). To test how sensitive this mapping is to prompt wording, all 2,789 non-empty labels were re-judged by the same model with a stricter prompt giving explicit definitions for all eight categories and boundary rules for benign, epithelial non-malignant and malignant (**Supplementary Table 2b**). The two prompts agreed on 96.3% of labels (Cohen’s κ = 0.955) overall and 94.8% of the 795 labels either prompt placed in one of those three boundary categories; a same-prompt, same-model test-retest run puts the judge’s own noise floor at 99.2% (κ = 0.991), so most of the 3.7% gap reflects genuine sensitivity to prompt wording rather than model stochasticity. Of the 41 boundary disagreements, 33 concerned whether a label denoted an epithelial cell or another non-neoplastic cell; only 7 crossed the malignant/non-malignant distinction and 1 the benign one; the boundary raised as highest-risk was the most stable in practice. To measure the effect on reported results, these 41 labels were reassigned to their strict-prompt category in a copy of the production mapping (22 of them changed the stored value), and accuracy, macro F1 and weighted F1 were recomputed with the evaluation pipeline, without new model calls, for the 46 agent–condition–dataset units whose outputs contained a reassigned label. Mean accuracy changed by −0.0001 under naïve/autonomous clustering and −0.0012 under ground-truth-derived clusters, and no agent’s mean changed by more than 0.006. BioMaster, which emits the taxonomy labels directly rather than free text, was unaffected. Individual datasets were more sensitive than the aggregates: the largest change was −0.43 (CASSIA, Li2017 colorectal, ground-truth-derived condition).

##### Metrics

Accuracy was computed as the fraction of cells whose harmonised predicted label matched the harmonised ground truth label. Macro F1 weighted each class equally regardless of class frequency; weighted F1 weighted by class frequency. For datasets where predicted cell counts did not match ground truth cell counts, evaluation was restricted to the intersection of shared cell barcodes. A run was marked successful if the agent produced a valid per-cell prediction file with barcodes matching the input dataset. Runs with unresolvable barcode mismatches were excluded from all analyses. BioMaster autonomous results are based on 56 of 73 datasets due to execution failures on the remaining 17 datasets; a failure was defined as the execution agent being unable to complete the planned steps within the permitted number of retries, resulting in no output file being produced; ground-truth-derived results are based on 62 of 73 datasets. n therefore differs by agent and condition (**Supplementary Table 1b**).

#### Quantification and Statistical Analysis

##### Statistical analysis

Tissue-level gains were tested with a two-sided Wilcoxon signed-rank test on per-dataset paired differences (ground-truth-derived minus naive accuracy, averaged across the agents that completed that dataset in both conditions), making the dataset rather than the individual agent row the unit of analysis, since the five agents’ scores on a given dataset are correlated rather than independent. p-values were adjusted across tissues with the Holm procedure. Because the smallest attainable two-sided p-value for an exact signed-rank test on n observations is 2/2ⁿ, tissues with five or fewer datasets cannot reach p < 0.05 under any outcome; these (colorectal, head and neck, kidney, liver, neuroendocrine, pancreas, prostate) are reported descriptively only, and sarcoma (n=1) is excluded from all cross-tissue comparisons. A percentile bootstrap was not used for tissue-level estimates: at these sample sizes it cannot produce values outside the observed range and under-covers, giving intervals narrower than the data justify. The overall gain was tested the same way across all 73 datasets (Supplementary Table 4), and each agent’s condition gain (Figure 1) was tested the same way on that agent’s per-dataset paired differences over the datasets it completed in both conditions. Differences in marker-gene usage between the two clustering conditions (**Supplementary Figure 2**) were tested per gene with Fisher’s exact test on run counts, Bonferroni-corrected across the 53 genes used in at least 10 runs.

Condition-level gains were reported as paired differences. For the four agents that completed all 73 datasets in both conditions this is equivalent to the difference of the two condition means. BioMaster completed 56 datasets under autonomous clustering and 62 under ground-truth-derived clusters, overlapping on 49; its reported gain is therefore the mean of the per-dataset differences across those 49 paired datasets (+0.093), rather than the difference between two means computed over non-identical dataset sets (+0.089), which would confound the effect of clustering condition with differences in dataset composition. The marginal condition means reported in **Table 2** (0.275 over 56 datasets; 0.364 over 62) are retained as descriptive summaries of each condition.

##### Ranking stability analysis

The stability of the five-agent ranking was tested with a cluster bootstrap over datasets (resampling datasets rather than agent rows, with replacement, 10,000 resamples). With 73 datasets the bootstrap is well behaved, unlike at the tissue level above. Within each of 10,000 resamples, agents were ranked by mean naive accuracy, mean ground-truth-derived accuracy, and mean paired oracle-minus-naive gain (computed per drawn-dataset-instance, using only agent-dataset pairs with both conditions present); stability was summarised as the percentage of resamples reproducing the observed five-agent order, and separately for each adjacent pair in that order.

##### Marker variability analysis

We tested whether BioMaster’s marker variability measurably affects accuracy. For the 47 of BioMaster’s 56 naive-condition runs with an extractable per-category marker set, a per-run consistency score was computed as the Jaccard similarity between that run’s marker genes for each cell type category and the modal (majority, >50% of runs) marker set for that category, weighted by per-category cell counts where available (44 of 47 runs) and otherwise averaged unweighted across categories. This score was correlated against that run’s accuracy using Pearson and Spearman coefficients, with a partial correlation controlling for tissue (via dummy-variable residualisation) to check for tissue-driven confounding.

## Data and code availability

CelltypeEval, the label-harmonisation and evaluation code used in this study, is available at https://github.com/Vincentcchu/CellTypeEval. The agent harnesses as run in this study, together with the preprocessing and evaluation scripts, are available at https://github.com/Vincentcchu/cell_agents, with each agent included as a submodule. The 73 datasets and their ground-truth annotations are available from the Curated Cancer Cell Atlas [23].

## AUTHOR CONTRIBUTIONS

MS and SP conceived the study and supervised the research. MS secured the funding. VC performed all analyses. All authors wrote and approved the manuscript.

## ACKNOWLEDGEMENTS

MS and SP were supported by a UKRI Future Leaders Fellowship (MR/Y034031/1).

## ETHICS DECLARATIONS

This study employs only publicly available data. All data comply with ethical regulations, with approval and informed consent for collection and sharing already obtained by the relevant consortia.

## DECLARATION OF INTERESTS

The authors declare no competing interests.

## Notes

https://github.com/Vincentcchu/CellTypeEval

https://github.com/Vincentcchu/cell_agents

### Competing Interest Statement

The authors have declared no competing interest.

