## Supplementary Material for "Workflow Design Limits LLM Agent Performance in Cancer Single-Cell RNA Sequencing Annotation"

[*] Corresponding authors**:** shi.pan@ucl.ac.uk and m.secrier@ucl.ac.uk


### Contents


Supplementary Table 1a. Datasets per tumour type.

Supplementary Table 1b. Runs completed per agent, by condition.

Supplementary Table 2a. Distribution of unique raw cell type labels across harmonised categories.

Supplementary Table 2b. Reliability of the label-harmonisation judge.

Supplementary Table 3. Per-agent per-tissue accuracy under both conditions.

Supplementary Table 4. Per-tissue gain from ground-truth-derived clustering, across all agents.

Supplementary Table 5. BioMaster execution plan for one representative successful run.

Supplementary Figure 1. Cell type annotation for a representative dataset (Sun2021, liver) across all five agents and both conditions.

Supplementary Figure 2. Consistency of BioMaster’s marker gene specifications.

**Supplementary Table 1a. Datasets per tumour type.** † Single-dataset tissue, excluded from all cross-tissue comparisons. ‡ Five or fewer datasets: reported descriptively only, because no exact test can reach $p < 0.05$ at this sample size (see Methods, Statistical analysis).

| Tumour type | Datasets |
| --- | --- |
| Brain | 8 |
| Breast | 7 |
| Colorectal ‡ | 2 |
| Head & Neck ‡ | 3 |
| Hematologic | 9 |
| Kidney ‡ | 4 |
| Liver ‡ | 2 |
| Lung | 7 |
| Neuroendocrine ‡ | 4 |
| Ovarian | 10 |
| Pancreas ‡ | 5 |
| Prostate ‡ | 4 |
| Skin | 7 |
| Sarcoma † | 1 |
| Total | 73 |

**Supplementary Table 1b. Runs completed per agent, by condition.** All condition-level gains reported in the paper are computed over the datasets in the “Completed both” column. For the four agents at 73/73 this is identical to the difference of the two condition means; for BioMaster it is not, because its two condition means are drawn from partly different dataset sets.

| Agent | Naive completed | Oracle completed | Completed both | Naive only | Oracle only |
| --- | --- | --- | --- | --- | --- |
| BioMaster | 56 / 73 | 62 / 73 | 49 | 7 | 13 |
| Biomni | 73 / 73 | 73 / 73 | 73 | 0 | 0 |
| CASSIA | 73 / 73 | 73 / 73 | 73 | 0 | 0 |
| CellTypeAgent | 73 / 73 | 73 / 73 | 73 | 0 | 0 |
| mLLMCelltype | 73 / 73 | 73 / 73 | 73 | 0 | 0 |

**Supplementary Table 2a. Distribution of unique raw cell type labels across harmonised categories.** Unique raw cell type labels produced by the five agents and present in the 3CA ground-truth annotations, and the harmonised category each was assigned to by CelltypeEval. Raw labels ranged from 3 to 205 characters (median 27); 118 exceeded 80 characters and three embedded marker gene lists in the label string. This heterogeneity is why harmonisation requires a judge model rather than a fixed lookup table. The judge is constrained to the eight taxonomy labels, so every label receives a category and none is dropped from metric computation.

| Harmonised category | Unique raw labels | % of labels |
| --- | --- | --- |
| Lymphoid | 609 | 21.8% |
| Myeloid | 608 | 21.8% |
| Epithelial_non_malignant | 553 | 19.8% |
| Other_non_neoplastic | 516 | 18.5% |
| Malignant | 230 | 8.2% |
| Fibroblasts | 186 | 6.7% |
| Endothelial | 83 | 3.0% |
| Benign | 5 | 0.2% |
| Total | 2,790 | 100% |

**Supplementary Table 2b. Reliability of the label-harmonisation judge.** “Original prompt” is the judge configuration used to produce the mapping behind every result in the paper (Methods, Label harmonisation); “stricter prompt” is the sensitivity check. Both comparisons cover the same 2,789 labels. Boundary agreement is restricted to labels either side placed in Benign, Epithelial_non_malignant or Malignant.

| Comparison | What it isolates | Agreement | Cohen's $\kappa$ | Boundary agreement |
| --- | --- | --- | --- | --- |
| gpt-5.2, original prompt, run twice | Judge's own noise floor (temperature 0) | 99.2% | 0.991 | 99.5% (n=794) |
| gpt-5.2, original vs stricter prompt | Sensitivity to prompt wording | 96.3% | 0.955 | 94.8% (n=795) |

**Supplementary Table 3. Per-agent per-tissue accuracy under both conditions.** Each cell shows naive/autonomous → ground-truth-derived accuracy, with the paired Δ in parentheses. * BioMaster did not complete every dataset of that tissue in both conditions, so its Δ is the mean per-dataset difference over the subset completed in both and is not the difference of the two means shown. Sarcoma (n=1) is excluded; tissues with five or fewer datasets are descriptive only (see Methods, Statistical analysis).

| Tissue | n | BioMaster | Biomni | CASSIA | CellTypeAgent | mLLMCelltype |
| --- | --- | --- | --- | --- | --- | --- |
| Brain | 8 | 0.10→0.27 (+0.19)* | 0.48→0.65 (+0.17) | 0.19→0.19 (+0.00) | 0.48→0.35 (−0.13) | 0.17→0.18 (+0.00) |
| Breast | 7 | 0.14→0.27 (+0.12)* | 0.46→0.60 (+0.14) | 0.42→0.42 (−0.01) | 0.15→0.44 (+0.29) | 0.44→0.44 (−0.01) |
| Colorectal | 2 | 0.03→0.65 (+0.65)* | 0.36→0.62 (+0.25) | 0.37→0.61 (+0.24) | 0.03→0.77 (+0.73) | 0.39→0.40 (+0.01) |
| Head & Neck | 3 | 0.07→0.28 (+0.21) | 0.80→0.87 (+0.08) | 0.64→0.73 (+0.09) | 0.23→0.62 (+0.39) | 0.71→0.72 (+0.01) |
| Hematologic | 9 | 0.22→0.29 (+0.12)* | 0.34→0.46 (+0.12) | 0.37→0.42 (+0.05) | 0.28→0.36 (+0.08) | 0.36→0.38 (+0.02) |
| Kidney | 4 | 0.38→0.41 (+0.10)* | 0.51→0.69 (+0.18) | 0.49→0.46 (−0.04) | 0.18→0.53 (+0.35) | 0.51→0.47 (−0.04) |
| Liver | 2 | 0.69→0.52 (−0.17) | 0.52→0.58 (+0.06) | 0.44→0.55 (+0.11) | 0.28→0.60 (+0.32) | 0.48→0.58 (+0.10) |
| Lung | 7 | 0.30→0.43 (+0.16)* | 0.67→0.77 (+0.10) | 0.61→0.76 (+0.14) | 0.37→0.75 (+0.37) | 0.71→0.77 (+0.06) |
| Neuroendocrine | 4 | 0.49→0.32 (−0.42)* | 0.36→0.55 (+0.19) | 0.38→0.44 (+0.06) | 0.64→0.54 (−0.10) | 0.33→0.38 (+0.05) |
| Ovarian | 10 | 0.31→0.41 (+0.10) | 0.66→0.86 (+0.20) | 0.54→0.74 (+0.20) | 0.33→0.63 (+0.30) | 0.51→0.61 (+0.11) |
| Pancreas | 5 | 0.27→0.41 (+0.03)* | 0.43→0.64 (+0.21) | 0.55→0.74 (+0.19) | 0.20→0.64 (+0.43) | 0.54→0.62 (+0.08) |
| Prostate | 4 | 0.39→0.54 (+0.06)* | 0.41→0.49 (+0.08) | 0.50→0.51 (+0.01) | 0.25→0.55 (+0.30) | 0.53→0.48 (−0.05) |
| Skin | 7 | 0.45→0.39 (−0.25)* | 0.61→0.68 (+0.07) | 0.59→0.60 (+0.00) | 0.16→0.71 (+0.55) | 0.61→0.64 (+0.03) |

**Supplementary Table 4. Per-tissue gain from ground-truth-derived clustering, across all agents.** Naive and oracle columns are the mean accuracy over all agent-dataset runs in that tissue. Mean paired $\Delta$ is the mean over datasets of each dataset's oracle-minus-naive difference, averaged across the agents that completed it in both conditions; Datasets $\Delta > 0$ counts datasets with a positive difference. Wilcoxon signed-rank tests are two-sided on the per-dataset differences, with Holm adjustment across the six testable tissues (✓ = survives at 0.05). Tissues with five or fewer datasets cannot reach $p < 0.05$ under an exact test and are descriptive only. Sarcoma (n=1) is excluded from the per-tissue rows but included in the All tissues row.

| Tumour type | n | Naive (all agents) | Oracle (all agents) | Mean paired $\Delta$ | Datasets $\Delta > 0$ | Wilcoxon p | Holm p |
| --- | --- | --- | --- | --- | --- | --- | --- |
| Ovarian | 10 | 0.468 | 0.649 | +0.181 | 9 / 10 | 0.004 | 0.023 ✓ |
| Hematologic | 9 | 0.319 | 0.382 | +0.075 | 8 / 9 | 0.008 | 0.039 ✓ |
| Brain | 8 | 0.296 | 0.329 | +0.036 | 5 / 8 | 0.383 | 0.383 |
| Lung | 7 | 0.546 | 0.703 | +0.170 | 7 / 7 | 0.016 | 0.062 |
| Skin | 7 | 0.490 | 0.639 | +0.150 | 6 / 7 | 0.031 | 0.094 |
| Breast | 7 | 0.328 | 0.430 | +0.102 | 5 / 7 | 0.156 | 0.312 |
| Pancreas | 5 | 0.409 | 0.610 | +0.212 | 5 / 5 | — | descriptive |
| Kidney | 4 | 0.418 | 0.510 | +0.108 | 3 / 4 | — | descriptive |
| Prostate | 4 | 0.420 | 0.510 | +0.079 | 3 / 4 | — | descriptive |
| Neuroendocrine | 4 | 0.440 | 0.458 | -0.002 | 2 / 4 | — | descriptive |
| Head & Neck | 3 | 0.489 | 0.643 | +0.155 | 3 / 3 | — | descriptive |
| Colorectal | 2 | 0.239 | 0.606 | +0.335 | 2 / 2 | — | descriptive |
| Liver | 2 | 0.484 | 0.568 | +0.084 | 2 / 2 | — | descriptive |
| All tissues | 73 | 0.409 | 0.531 | +0.125 | 61 / 73 | 9.3e-10 | — |

**Supplementary Table 5. BioMaster execution plan for one representative successful run (brain dataset, Choudhury et al., 2022).** Each row corresponds to one planned step as generated by the BioMaster planning agent. This example illustrates the plan-execute structure and the two workflow features discussed in the main text: single-pass clustering with no inspection loop (Step 3) and marker gene sets specified from LLM priors at planning time (Step 4). Marker gene sets in Step 4 are specific to this run and vary across datasets and runs (see Supplementary Figure 2 for the distribution across the 111 runs, from both clustering conditions, that specified explicit marker sets). Input and output filenames are abbreviated for clarity.

| Step | Description | Input | Output | Tool | Limitation | Note |
| --- | --- | --- | --- | --- | --- | --- |
| **1** | Load unannotated scRNA-seq data. Read .h5ad file to obtain AnnData object containing raw gene expression counts and metadata. | Data_Choudhury2022_Brain.h5ad | loaded_Data_Choudhury2022_Brain.h5ad | Scanpy | — | — |
| **2** | Quality control, normalisation, and highly variable gene selection. Filter cells by mitochondrial %, total UMIs, and detected genes. Normalise counts and apply log transformation. | loaded_Data_Choudhury2022_Brain.h5ad | preprocessed_Data_Choudhury2022_Brain.h5ad | Scanpy | — | — |
| **3** | PCA, neighbourhood graph, and Leiden clustering. Parameters selected once with no subsequent inspection, assessment, or refinement step in the plan. | preprocessed_Data_Choudhury2022_Brain.h5ad | clustered_Data_Choudhury2022_Brain.h5ad | Scanpy | **Workflow limitation 1** | Single-pass clustering; no inspection or refinement loop between Steps 3 and 4. |
| **4** | Cell type annotation using marker gene sets generated from LLM priors during planning (dataset-specific; not representative of all runs):<br>• Lymphoid: CD3D, CD3E, CD2, CD7<br>• Myeloid: CD14, LYZ, CD68, ITGAM<br>• Endothelial: PECAM1, VWF, CDH5<br>• Fibroblasts: DCN, COL1A1, COL1A2, FAP<br>• Epithelial: EPCAM, KRT18, KRT8, KRT19<br>• Malignant: MKI67, TOP2A, CDK1, CCNB1<br>• Benign: S100B, GFAP, OLIG2 | clustered_Data_Choudhury2022_Brain.h5ad | annotated_CellTypes_Data_Choudhury2022_Brain.h5ad | Scanpy | **Workflow limitation 2** | Marker sets generated stochastically from LLM priors; vary across datasets and runs. See Supplementary Figure 2. |

| Step | Description | Input | Output | Tool | Limitation | Note |
| --- | --- | --- | --- | --- | --- | --- |
| | • Other: AQP4, MBP, OLIG1<br>Gene expression scores computed per cluster; best-match label assigned to adata.obs['cell_type']. | | | | | |
| **5** | Save annotated AnnData object. Predicted cell type labels stored in adata.obs['cell_type'] alongside processed expression data and clustering results. | annotated_CellTypes_Data_Choudhury2022_Brain.h5ad | annotated_brain.h5ad (final output) | Scanpy | — | — |

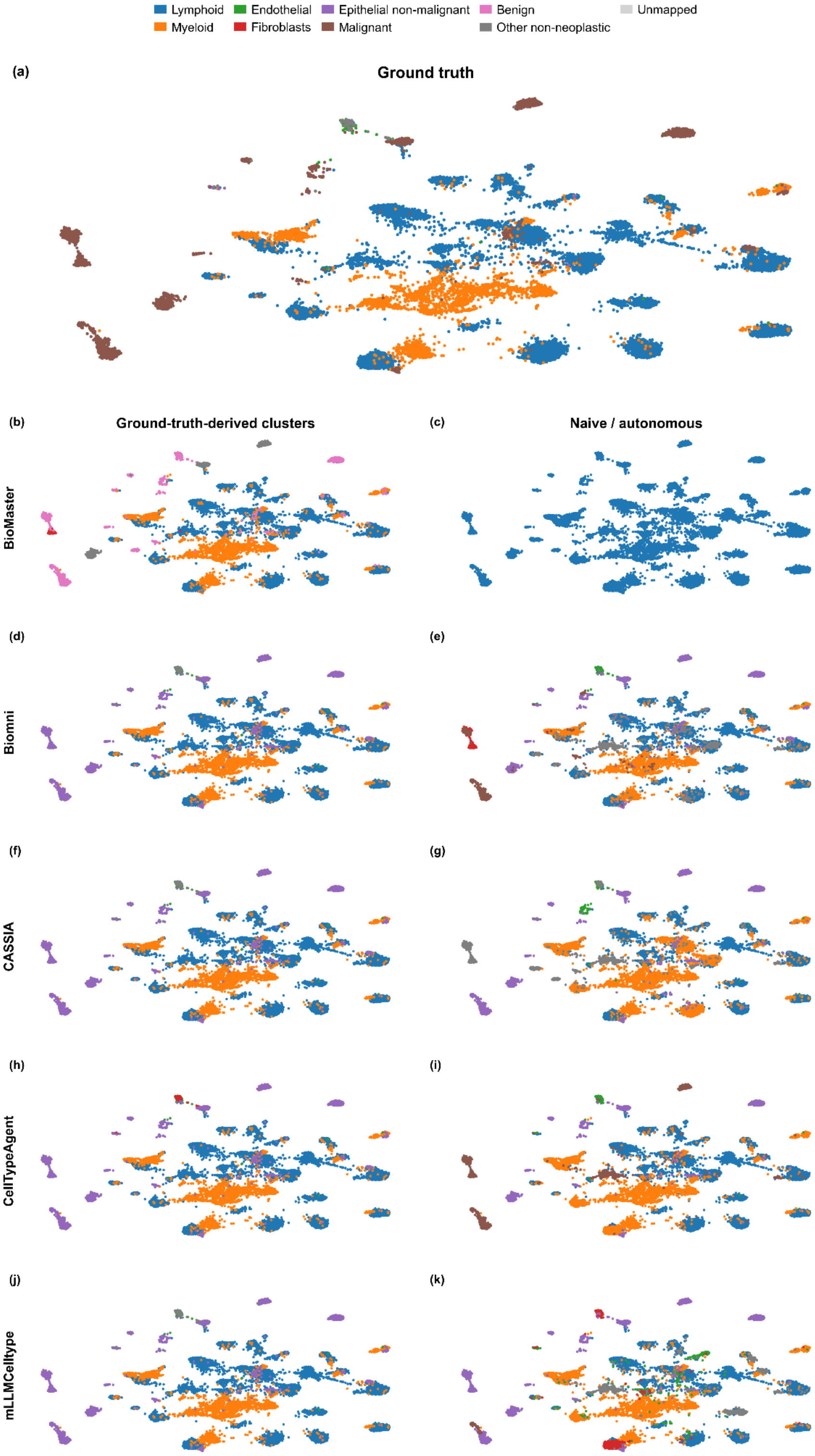


**Supplementary Figure 1. Cell type annotation for a representative dataset (Sun2021, liver) across all five agents and both experimental conditions, projected onto a shared UMAP embedding.** (a) Ground truth annotation. (b, d, f, h, j) Ground-truth-derived cluster condition for BioMaster, Biomni, CASSIA, CellTypeAgent and mLLMCelltype respectively; (c, e, g, i, k) naive/autonomous condition for the same five agents in the same order. Colours indicate the eight-label cell type taxonomy used throughout the study, plus Unmapped for cells the agent did not assign a label. The quantitative gains for these conditions are reported in Table 1 and Figure 1 of the main text.

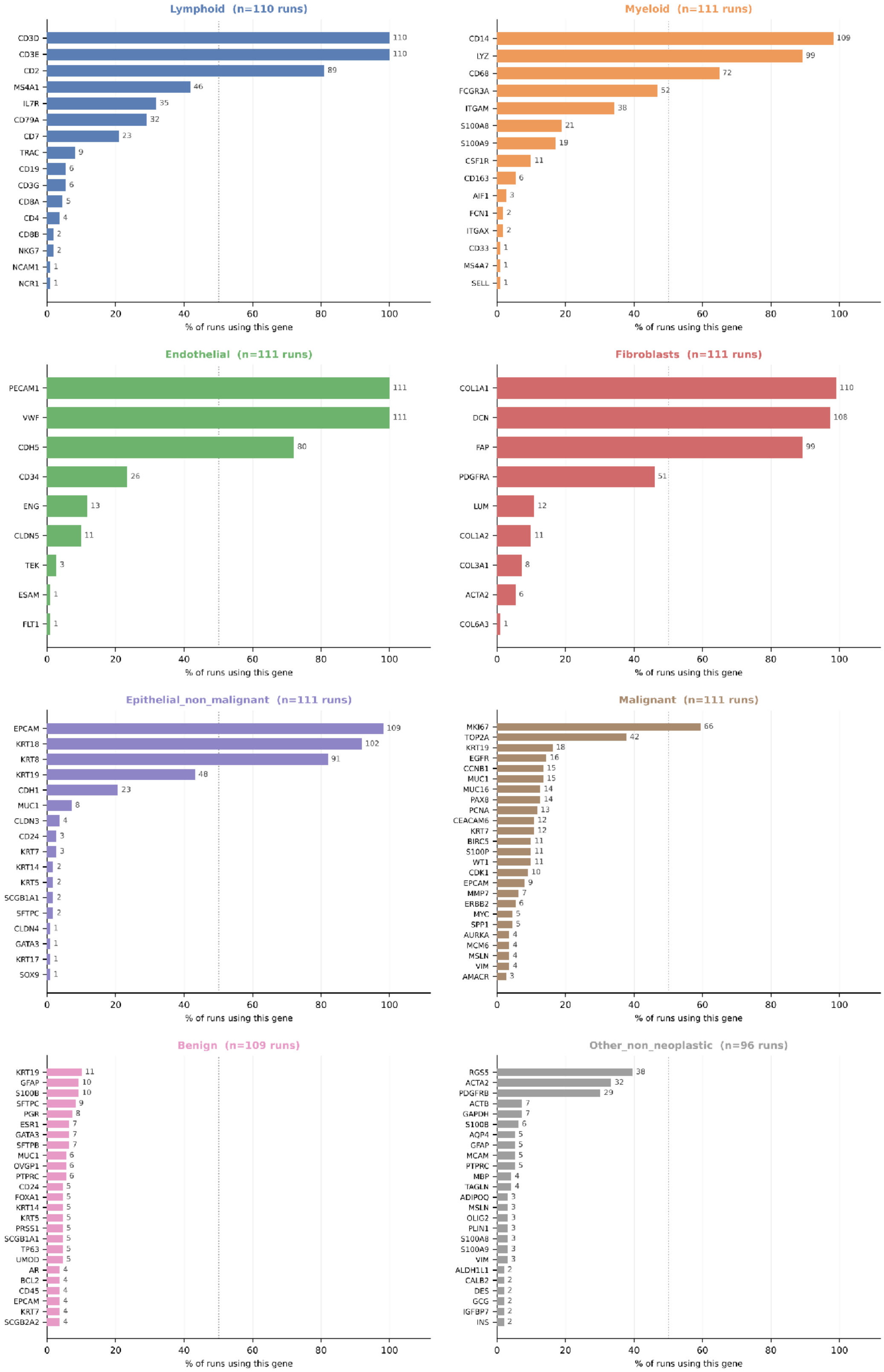



**Supplementary Figure 2. Consistency of BioMaster’s marker gene specifications.** For each of the eight taxonomy categories, bars show the percentage of BioMaster runs that included each gene in that category’s marker set, across the 111 runs, pooled over the naive/autonomous and ground-truth-derived conditions, that specified explicit marker sets. Numbers at the end of each bar are run counts, n in each panel is the number of runs that specified markers for that category, and the dotted line marks 50%. Gene usage did not differ significantly between the two conditions for any of the 53 genes used in at least 10 runs (Fisher’s exact test, Bonferroni-corrected; Methods, Statistical analysis).
